# TLR7 Signaling Shapes Local Cytokine Milieu and Drives Aortic Medial Degeneration

**DOI:** 10.64898/2026.12.21.775939

**Authors:** Xiaoyan Qi, Mingmei Liao, Tom Li, Gang Su, Allison G. Soule, Xuanxuan Yu, Guoshuai Cai, Eric Jeng, Gilbert R. Upchurch, Zhihua Jiang

**Affiliations:** Division of Vascular Surgery and Endovascular Therapy, University of Florida College of Medicine, Gainesville, FL 32601, United States; Division of Thoracic and Cardiovascular Surgery, University of Florida College of Medicine, Gainesville, FL 32601, United States; Department of Surgery Genomics Core, University of Florida College of Medicine, Gainesville, FL 32601, United States

**Keywords:** Toll-like receptor 7 (TLR7), Ascending thoracic aortic aneurysm and dissection (aTAAD), Medial degeneration, Type 2 inflammation, Smooth muscle cells (SMCs)

## Abstract

**Background:** Chronic inflammation and progressive medial degeneration are hallmarks of ascending thoracic aortic aneurysms and dissections (aTAADs), yet the mechanisms linking these processes remain poorly defined. We investigated whether Toll-like receptor 7 (TLR7), an endosomal RNA sensor, contributes to aTAAD development by linking tissue injury to local inflammation.

**Methods:** Mouse aTAADs induced by smooth muscle cell (SMC)-specific *Tgfbr1* deletion (*Tgfbr^1iko^*) served as the primary experimental model. Pharmacological and genetic approaches were employed to determine the pathogenic role of TLR7. Human aortic tissues and primary aTAAD SMCs were examined to further investigate the proposed pathogenic mechanisms and assess their clinical relevance.

**Results:** *Tgfbr^1iko^* aTAADs exhibited increased TLR7 expression and signaling activity, accompanied by enhanced RNA oxidation, extracellular RNA accumulation, and MLKL activation. RNAs isolated from advanced *Tgfbr^1iko^* aTAADs exhibited enhanced immunostimulatory activity compared to those extracted from control aortas or early-stage aTAADs. Pharmacological inhibition of TLR7 with M5049 attenuated aortic enlargement and medial degeneration. The pathogenic role of TLR7 was independently confirmed by genetic deletion of *Tlr7* in a second aTAAD model. Notably, both immune and nonimmune cells in aTAADs expressed TLR7 as well as type 2- and Th17-associated cytokines. TLR7 inhibition selectively reduced levels of these cytokines, without altering local Th1-associated cytokines or systemic cytokine profiles. Human aTAADs recapitulated key cellular and molecular features identified in mouse aTAADs. Stimulation of human aTAADs with R848 induced IL4 but not IFNγ production. In human SMCs, IL13 increased caspase 3 expression and promoted cell death, whereas IL17 induced chondrogenic and osteogenic transcriptional programs, characterized by increased SOX9 and RUNX2 expression.

**Conclusions:** TLR7 shapes the local cytokine milieu and drives aortic medial degeneration. Our findings support a feed-forward model in which endogenous RNA sensing by TLR7 couples tissue injury to persistent inflammation, promoting SMC death and phenotypic reprogramming and thereby perpetuating medial degeneration.

## Introduction

Medial degeneration, characterized by smooth muscle cell (SMC) loss, elastic fiber fragmentation, and mucoid extracellular matrix accumulation, is a hallmark pathology of thoracic aortic aneurysms and dissections (TAADs)^1,2^. Mounting evidence implicates chronic inflammation as an important contributor to progressive medial degeneration^3,4^, yet the mechanisms that initiate and sustain inflammatory responses remain poorly understood. Despite considerable interest in targeting inflammation, anti-inflammatory therapies to limit medial degeneration have not been established. The pathological consequences of inflammation depend not only on its magnitude but also on the composition of the local cytokine milieu. Understanding the regulation of local cytokine responses and their impact on SMC fate may therefore provide opportunities to selectively target detrimental inflammation.

SMC death is a prominent feature of medial degeneration. In addition to apoptosis, recent studies have implicated necroptosis, pyroptosis, and ferroptosis in medial degeneration. These cell death pathways differ in their mechanisms and consequences^5^. Lytic cell death leads to the release of intracellular constituents that function as damage-associated molecular patterns (DAMPs), activating pattern-recognition receptors (PRRs) and triggering inflammatory responses. Apoptotic cells may also release DAMPs when their clearance is impaired^5^. Thus, extensive SMC death may not only compromise the structural integrity of the aortic wall but also generate endogenous inflammatory stimuli that couple medial degeneration to sustained local inflammation.

Self-RNAs, including microRNAs and oxidized RNAs, can act as DAMPs to stimulate endosomal Toll-like receptors (TLRs). Under physiological conditions, recognition of self-RNAs is restricted subcellular compartmentalization and RNA modifications. During tissue injury, however, alterations in the immunostimulatory properties and accessibility of self-RNAs may trigger innate immune signaling and inflammatory cytokine production^6^. RNA sensing can also trigger inflammatory cell death through PANoptosis^7^. These findings suggest that RNA DAMPs may drive a feed-forward cycle consisting of RNA sensing, cell death, and RNA release, perpetuating tissue injury. However, whether endogenous RNA sensing contributes to such a cycle in aortic medial degeneration remains unknown.

TLR7 is an endosomal receptor that recognizes single-stranded RNAs (ssRNAs) and mediates innate immune responses to both pathogen-derived and endogenous ssRNAs^8^. In our previous study, TLR7 expression was upregulated in aTAADs induced by SMC-specific deletion of *Tgfbr1* (*Tgfbr1^iko^*), and TLR7 was predicted to be one of the top upstream regulators of early gene expression changes^9^. These findings raised a critical question of whether TLR7 signaling actively contributes to pathogenesis of aTAADs. The present study tested the hypothesis that activation of TLR7 signaling by endogenous RNAs promotes medial degeneration and aTAAD development.

## Methods

### Data Availability

The data supporting the findings of this study are available upon reasonable request to the corresponding author.

### Animals and mouse aTAAD models

Animal experiments conformed to the NIH *Guide for the Care and Use of Laboratory Animals* and were approved by the University of Florida Institutional Animal Care and Use Committee. *Tgfbr1iko* aTAADs were induced by SMC-specific deletion of *Tgfbr1* in male *Tgfbr1f/f.Myh11-CreER+* mice (11–16 weeks old) using tamoxifen^10^. The day of the first injection was designated d1. Vehicle-treated mice of the same genotype served as controls. An independent model was induced in male WT and *Tlr7*-deficient mice (11-16 weeks old) by topical application of active elastase (Act E) to the ascending aorta and administration of β-aminopropionitrile (BAPN, 0.2% in drinking water)^11^. Heat-inactivated elastase (Inact E) served as the control challenge. Male mice were used because the *Myh11-CreER* allele is Y-linked and to maintain consistency between models. Mice received Ethiqa-XR and inhaled isoflurane for procedures and were euthanized by exsanguination under deep anesthesia.

### Pharmacological interventions and aortic imaging

Hydroxychloroquine (0.3 mg/ml in drinking water) and M5049 (1.0 or 5.0 mg/kg, daily oral gavage) were administered beginning three days before induction of *Tgfbr1* deletion. Saline-treated mice served as controls. Ascending aortic diameters were assessed by B-mode ultrasonography as described previously^12^.

### Human aortic tissues

Human aTAADs were obtained from patients undergoing surgical repair and control ATAs from deceased organ donors. The study was approved by the Institutional Review Board of the University of Florida (IRB201900153) and conducted in accordance with the Declaration of Helsinki. Patients provided written informed consent; donor tissues were procured through an organ procurement organization under its established protocols. Demographic and clinical characteristics are provided in Table S1.

### Morphology and in situ assays

Mouse aortas were perfusion-fixed and processed for histology. Morphometric measurements were averaged across three sectioning levels (100 microns apart). Medial and adventitial areas and circumferential extents of medial loss and intramural hematoma were normalized to external elastic lamina length. Medial loss, intramural hematoma (IMH), and intimomedial tears were quantified.

Immunohistochemistry, immunofluorescence, and RNAscope were performed on paraffin sections. RNase A or DNase I pretreatment was used to differentiate oxidized RNA- and DNA-derived signals. Extracellular RNA was assessed on frozen sections using SYTO RNASelect and confocal microscopy. was defined by four or fewer elastic lamellae or at least a 50% reduction in medial thickness. CD68-positive areas were normalized to the region of interest, while medial *Il13* transcript counts were normalized to the number of nuclei.

### RNA stimulation

Quantitative PCR was performed with primers and probes listed in Table S2. Mouse bone marrow-derived dendritic cells (BMDCs) were prepared from WT mice and stimulated with aortic RNAs delivered by Lipofectamine 3000. Unloaded Lipofectamine and R848 (150 or 300 ng/ml) served as negative and positive controls, respectively. After 24 hours, type I interferon bioactivity in culture supernatants was assessed using B16-Blue IFNα/β reporter cells.

### Flow cytometry and Western blotting

Single-cell suspensions from mouse and human aortas were prepared by enzymatic digestion. Surface and intracellular staining were performed using antibodies listed in Table S4. Protein abundance was assessed by Western blotting and quantified using an Odyssey CLx Imaging System.

### Cytokine profiling

Cytokines in mouse aortic lysates and blood were profiled using Luminex assays. Cells isolated from the inner flap of human aTAADs were stimulated with R848 (10 or 1000 ng/ml) or vehicle for 24 hours.

Cytokines in culture supernatants were assessed by Luminex. Assay panels are listed in Table S5.

### Single-cell RNA sequencing

Three published human aortic single-cell RNA-sequencing datasets (GSE189795, GSE213740, GSE222318) were reanalyzed to determine the frequencies of SMCs expressing *TLR7*, *IL4*, *IL13*, and *IL17A* in ATAs and aTAADs.

### Human aTAAD SMCs

Primary SMCs were isolated from the medial layer of human aTAADs by enzymatic digestion. Cells were stimulated with IL13, IL17, and/or R837 at the indicated concentrations. Passage-7 SMCs were used in initial experiments and passage-3 SMCs from independent aTAADs in subsequent studies. Cell death was quantified by propidium iodide staining and flow cytometry after 24 hours of stimulation. For phenotypic reprogramming, stimulation continued for two weeks.

### Statistical analysis

Data are presented as mean ± SEM. Paired or unpaired Student’s *t* tests, one- or two-way ANOVA, or two-way repeated-measures ANOVA were used as appropriate, with Holm-Sidak post hoc comparisons. Multiple *t* tests were corrected using the Benjamini-Krieger-Yekutieli procedure in R. Normality and equal variance were evaluated, and transformations were applied when necessary. Statistical tests and false discovery rate thresholds are specified in figure legends. For analyses without FDR correction, a two-sided *P* value <0.05 was considered statistically significant.

## Results

### TLR7 signaling is activated during aTAAD development

We previously reported that *Tgfbr1^iko^* mice develop spontaneous aortic dissections (defined as intimomedial tears and intramural hematoma in the ascending aorta) and rupture (defined as death with hemothorax) from ascending to suprarenal aortas^10^. The phenotype has since shifted toward aortopathy limited to the ascending aorta, characterized by early intimomedial tears, intramural hematoma (IMH), and subsequent progressive medial degeneration^9^. We designated this aortopathy as aTAAD in the present study. Ascending thoracic aortas (ATAs) from vehicle-treated, age- and sex-matched Tgfbr1^f/f^.Myh11-CreER^+^ mice served as controls. Human aortic tissues included patient aTAADs and organ donor ATAs (Table S1). Expression of the TLR7 responsive genes, *TLR7* and *CXCL10*^14,15^, was quantified using qPCR. *Tlr7* and *Cxcl10* expression was significantly elevated in mouse aTAADs on day 7 (d7) compared with ATA controls (Figure 1A). Their expression increased further by d14, reaching approximately 30- and 15-fold the levels of controls for *Tlr7* and *Cxcl10*, respectively (Figure 1B).

**Figure 1.**
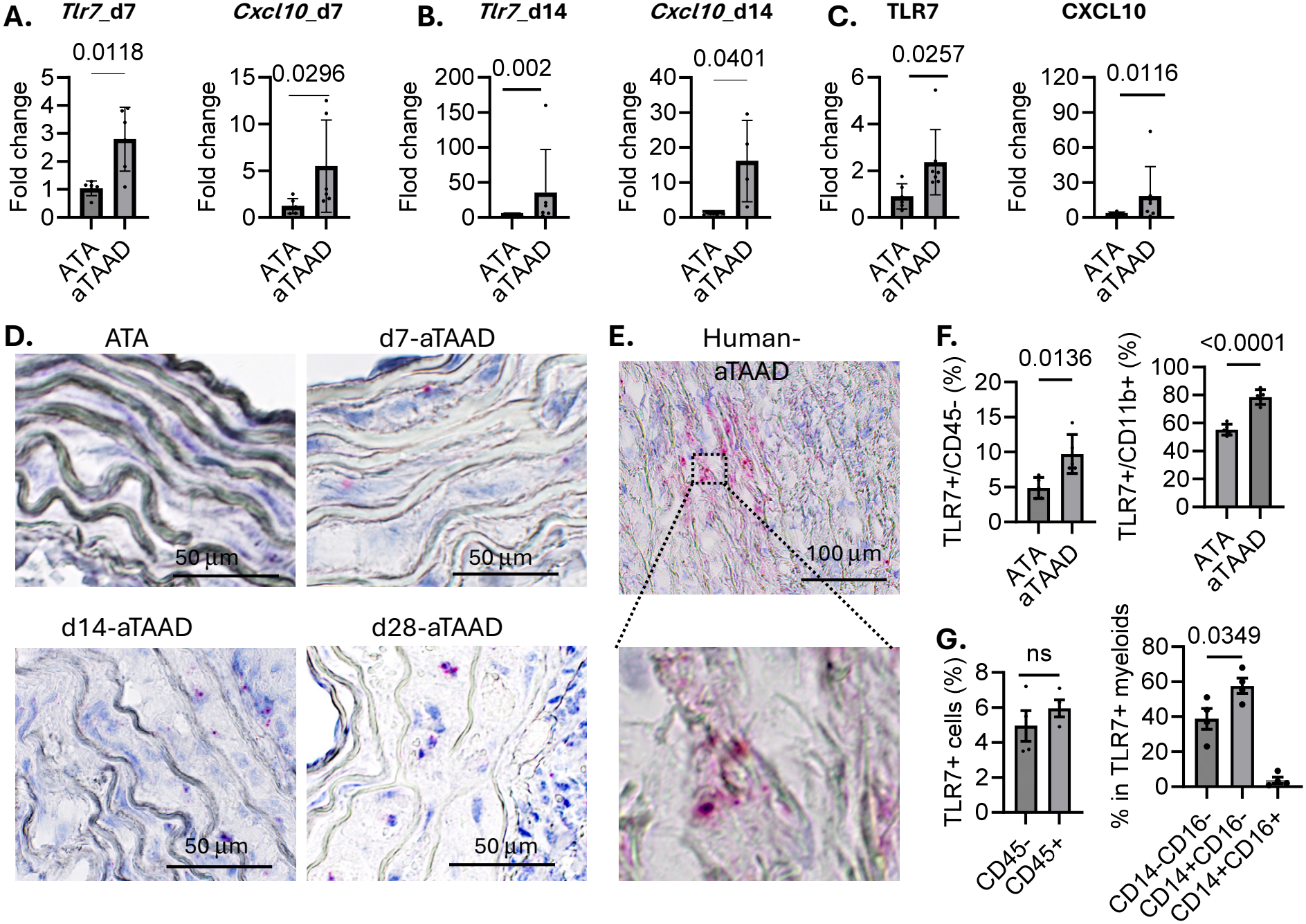
TLR7-associated signaling activity was elevated in both mouse and human aTAADs. A–B, Expression of *Tlr7* and its responsive gene *Cxcl10* in mouse *Tgfbr1iko* aTAADs and control ATAs at d7 (A) and d14 (B, n=6 per genotype and time point). C, Expression of *TLR7* and its responsive gene *CXCL10* in human ATAs (n=6) and aTAADs (n=6). D, RNAscope assays for *Tlr7* expression in mouse ATAs and *Tgfbr1iko* aTAADs at the indicated time points (n=3–7). E, RNAscope assay for *TLR7* expression in a representative human aTAAD. Red/purple: *Tlr7/TLR7* mRNA transcripts; blue: hematoxylin nuclear counterstain. F, Flow cytometry analysis of TLR7-expressing cells in d14 mouse ATAs (n=5) and aTAADs (n=5). G, Flow cytometry analysis of TLR7-expressing cells in human aTAADs (n=4). Data were analyzed using unpaired t-tests.

Similarly, expression of *TLR7* and *CXCL10* was significantly elevated in human aTAADs compared with ATA controls (Figure 1C). Total STAT1 expression was comparable between human ATAs and aTAADs (Figure S1A and S1B). STAT1 phosphorylation, an indicator of TLR7 activation^16^, tended to be higher in aTAADs than in ATAs, although the difference is not significant (Figure S1C and S1D). These results suggest that TLR7 signaling is activated in both mouse and human aTAADs.

Under non-inflammatory conditions, TLR7 is predominantly expressed in immune cells, with only minimal expression in the aorta^17^. To identify cellular sources for TLR7 in aTAADs, we first examined *TLR7* expression using RNAscope. Assay specificity was validated using positive and negative control probes in mouse (Figure S2A) and human (Figure S2B) tissues. In *Tgfbr1^iko^* aTAADs, *Tlr7* transcripts were readily detected in the media by d7. By d14, *Tlr7* expressing cells were distributed throughout the aortic wall and clustered near intimomedial tears. At d28, *Tlr7* expressing cells remained prominent within medial regions with widened interlaminar spaces but became less abundant in the adventitia (Figure 1D and S2C). Therefore, *Tlr7* expression undergoes spatial redistribution during aTAAD development and is enriched in regions associated with active tissue remodeling and inflammation. In human aTAADs, *TLR7* transcripts were detected in the intima, media, and adventitia, with marked inter-specimen heterogeneity in spatial distribution and cluster size (n=9, Figure 1E and 2SD).

To identify TLR7 expression cells at the protein level, we screened commercially available antibodies. Although multiple antibodies lacked sufficient specificity for immunohistochemistry (IHC) or Western blotting (WB) (data not shown), we identified one suitable for flow cytometry in both species (Figure S3A and S3B). Mouse analyses were focused on d14, when *Tlr7*+ cells were abundant (Figure S2C).

Fewer than 5% of nonimmune (CD45−) cells expressed TLR7 in control ATAs, whereas this subset increased to nearly 10% in aTAADs (Figure 1F, left panel). Among immune cell subsets (CD45+), TLR7 expression was detected predominantly in macrophages (CD11b+Ly6G-Ly6C-), and the frequency of TLR7+ macrophages was significantly higher in *Tgfbr1^iko^* aTAADs than in ATA controls (Figure 1F, right panel). Few monocytes (CD11b+Ly6C+) and virtually no lymphocytes (CD45+CD11b−; Figure S3A) expressed TLR7.

In human aTAADs, TLR7 was expressed in both vascular (CD45-) and immune cells (CD45+, Figure 1G, left panel). Among immune cells, TLR7 was detected predominantly in myeloid cells (CD45+CD11b+) and rarely in lymphocytes (CD45+CD11b-) (Figure S3B). Most TLR7 expressing myeloid cells were classical monocytes (CD14^+^CD16^−^, Figure 1G, right panel). Back-gating of the CD14^−^CD16^−^ cells revealed substantial variation in cell size and granularity (data not shown), suggesting a heterogeneous myeloid population.

Collectively, these results demonstrate that TLR7 expression in aTAADs is not restricted to immune cells and suggest that TLR7 signaling may contribute to aortic medial degeneration through its effects on diverse cellular targets.

### Multiple cellular events associated with RNA-DAMP generation are activated in aTAADs

Nucleic acid oxidation was assessed using an antibody against 8-oxo-guanine in d7 mouse aTAADs and ATA controls, as well as human aTAADs and donor ATAs. Specimens were pretreated with vehicle, DNase I, or RNase A to distinguish RNA- from DNA-derived signals.

Oxidized guanine signals were present predominantly in the media of mouse aTAADs while nearly absent in control ATAs (Figure 2A, top row). RNase A treatment diminished these signals, whereas DNase I treatment resulted in little change in their intensity or spatial distribution (Figure 2A, middle and bottom rows), suggesting that RNA oxidation accounted for most of the detected signals. Unlike mouse specimens, both human aTAADs and ATAs exhibited 8-oxo-guanine positive signals in the intimal and medial layers. The signals frequently appeared in scattered clusters. Treatment with RNase A and DNase I yielded variable changes in signal intensity and spatial distribution, indicating contributions from both oxidized RNA and DNA. No consistent difference was observed between the two groups (Figure 2B). The presence of oxidized nucleic acids in ATAs suggests that nucleic acid damage may accumulate in the human ascending aorta before aneurysmal enlargement becomes apparent.

**Figure 2.**
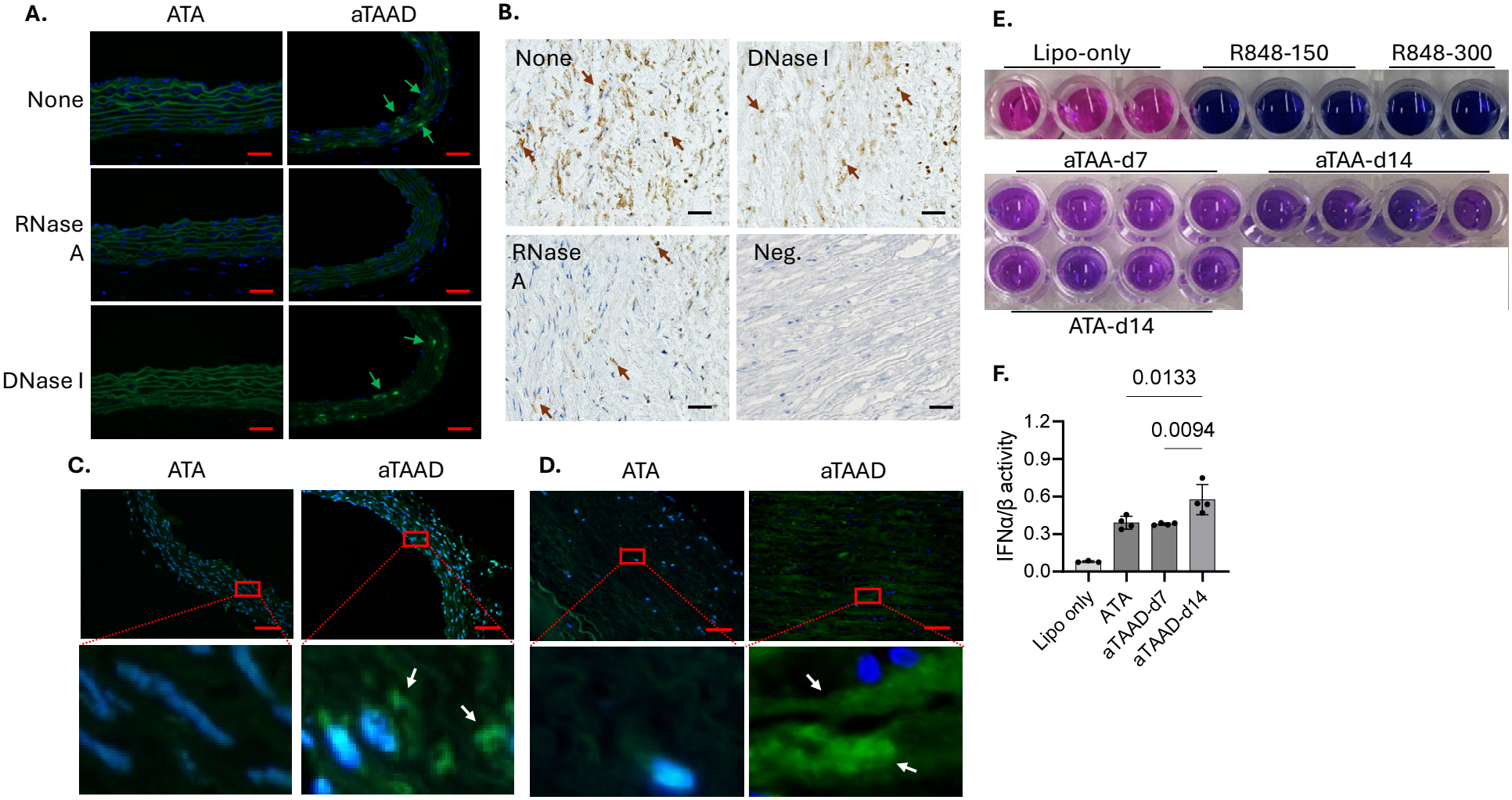
Both mouse and human aTAAs exhibited evidence of RNA-DAMP generation. A-B, Immunofluorescence and immunohistochemistry detection of oxidized nucleic acids in mouse (A, d7; n=6-7 per group) and human (B, n=8-9 per group) aortic samples, respectively. Arrows indicate oxidized nucleic acid signals. Because no consistent difference was observed between human ATAs and aTAADs, only a representative aTAAD is shown. Neg: mouse IgG negative control. C and D, Confocal microscopy of mouse (C) and human (D) aortic samples labeled with SYTO RNASelect probes. Green: RNA signals (white arrows); blue: DAPI counterstain. E, RNA immunostimulatory potency assessed by functional assays with QUANTI-Blue™ detection. Increasing purple color intensity indicates greater IFNα/β activity. Lipo-only: unloaded Lipofectamine controls; R848-150 and -300: positive controls containing 150 and 300 ng/ml R848, respectively. F, Absorbance quantification of the assay shown in E. Data were analyzed using one-way ANOVA. Scale bars: 50 μm.

We then assessed accumulation of extracellular RNAs (exRNAs) in mouse and human aTAADs using SYTO RNASelect, an RNA-selective fluorescence probe^18^.) Assay specificity was verified by confocal microscopy to distinguish RNA- from DNA-derived signals (Figure S4A and S4B). Mouse ATAs exhibited weak RNA signals (Figure 2C left panels). In contrast, stronger and more extensive RNA signals were detected in aTAADs throughout the medial layer, with some colocalized at considerable distances from nearby nuclei (Figure 2C right panels), suggesting the extracellular localization. Similarly, human exhibited stronger and more extensive exRNA signals than ATAs (n=8; Figure 2D).

To investigate potential cellular events leading to RNA release, we examined the occurrence of lytic cell death in aTAADs. We have demonstrated a critical role of GSDMD in aTAAD formation^11^. In this study, we assessed the activation of MLKL, a molecular executioner of necroptosis^5^. IHC assays were performed using an antibody specific to phosphorylated MLKL (pMLKL). In moue aTAADs, pMLKL (Ser 345) positive cells were frequently observed in the medial layer at d7 and d14. By d28, pMLKL+ cells were clustered in areas with extensive media loss while scarce in regions with preserved wall structure. Few pMLKL+ cells were detected in ATA controls (Figure S5A). Similarly, pMLKL (Ser 358) was detected in human aTAADs, whereas control ATAs were largely negative (Figure S5B).

To assess the immunostimulatory activity of endogenous RNAs, we stimulated bone marrow-derived dendritic cells (BMDCs) with total RNAs extracted from mouse ATAs and d7 or d14 aTAAD using lipofectamine 3000 for RNA delivery. Unloaded Lipofectamine and R848 served as negative and positive controls, respectively. Following dose optimization (Figure S6), BMDCs were treated with RNA (10 µg/ml) or R848 (150 or 300 ng/ml) for 24 hours. IFNα/β activity in the supernatant was assessed using B16-Blue™ IFNα/β reporter cells.

R848 induced strong IFNα/β activity at both concentrations, whereas unloaded lipofectamine did not. RNAs from ATAs induced significantly greater IFNα/β activity than unloaded Lipofectamine, demonstrating the immunostimulatory potential of endogenous RNAs from normal aortic tissues. RNAs from d7 aTAADs exhibited comparable potency to those from control ATAs, whereas RNAs from d14 aTAADs elicited significantly greater IFNα/β activity (Figure 2E and 2F). These findings demonstrate that the immunostimulatory activity of aortic RNAs increases as medial degeneration progresses, supporting the possibility that endogenous RNA ligands contribute to sustained inflammatory signaling in aTAADs.

### Pharmacological inhibition of TLR7 signaling attenuates aTAAD development

To investigate the contribution of TLR7 signaling to aTAAD development, we initially treated *Tgfbr1^iko^* mice with hydroxychloroquine (HCQ), an inhibitor of endosomal TLR signaling^19^. HCQ or saline was administered in the drinking water (0.3 mg/ml), providing an estimated dose of 40–60 mg/kg. Treatment began three days before induction of *Tgfbr1* deletion. Ultrasound imaging revealed significantly less aortic dilation in HCQ-treated mice over four weeks (p=0.017; Figure S7A). Gross examination confirmed smaller aTAADs and detected fresh IMHs in four of seven control aTAADs versus one of seven HCQ-treated aTAADs (Figure S7B and S7C). HCQ-treated aTAADs also exhibited fewer intimomedial tears and less extensive IMH spreading (Figure S7D).

To assess the contribution of TLR7 signaling more specifically, we employed M5049, a selective dual inhibitor of TLR7 and TLR8 with minimal activity against other TLRs^20^. M5049 was administered at a 1.0 or 5.0 mg/kg/day for 28 days, beginning three days before induction of *Tgfbr1* deletion. M5049 significantly attenuated aTAAD dilation during the first two weeks and halted further enlargement during the subsequent two weeks, whereas control aTAADs continued to dilate. Both doses produced comparable protection throughout the four-week period (Figure 3A).

**Figure 3.**
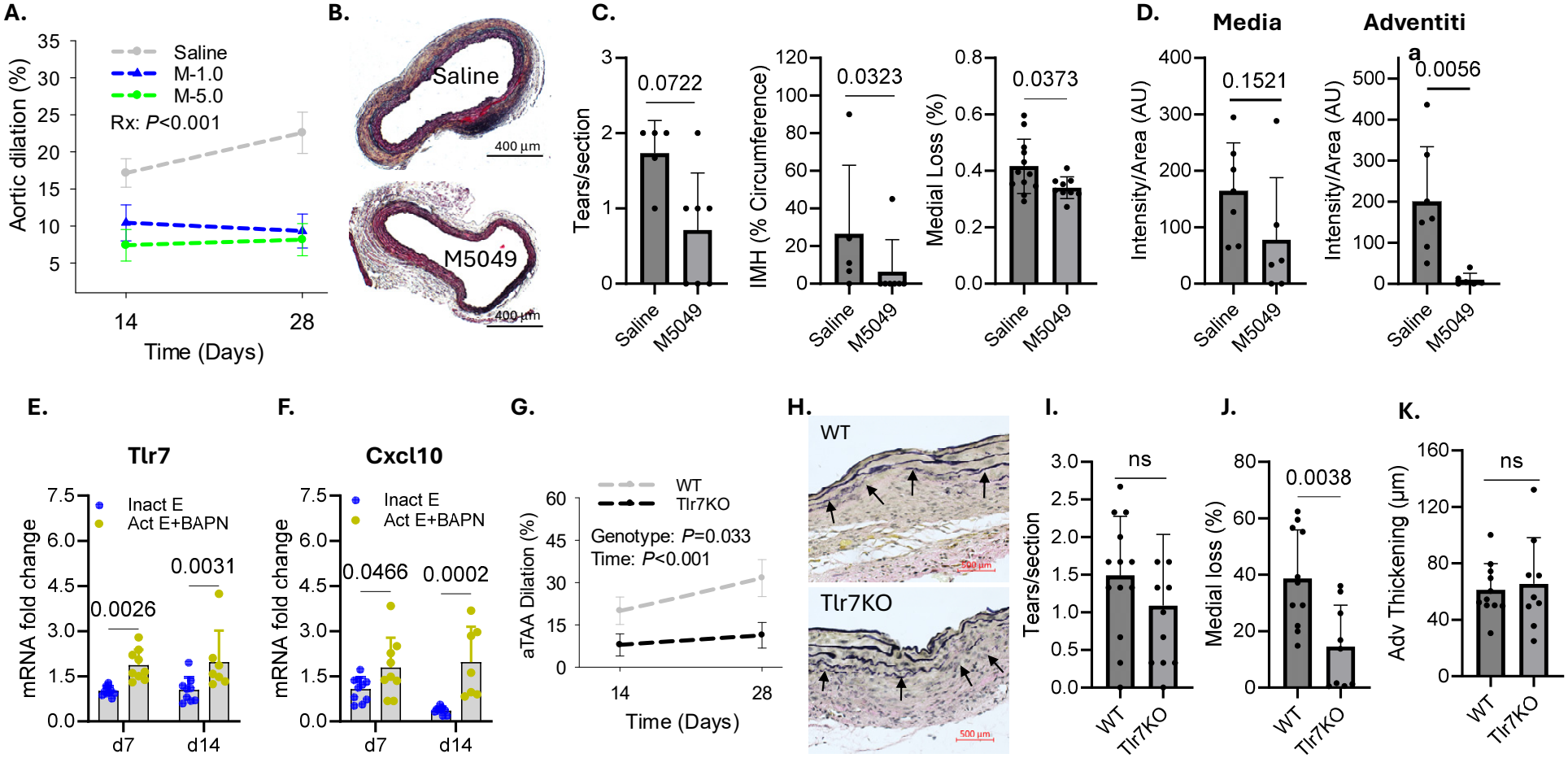
TLR7 inhibition attenuated aortic dilation and medial degeneration across two distinct mouse aTAAD models. A-D and E-K show results from the *Tgfbr1^iko^* and Act E+BAPN models, respectively. A, Aortic dilation in *Tgfbr1^iko^* mice treated with saline (n=12), M5049 (1.0 mg/kg/day; n=9), or M5049 (5.0 mg/kg/day; n=12). Data were analyzed using two-way RM ANOVA. B, Movat’s staining of aTAADs collected on d28. C, Quantification of intimomedial tears, circumferential IMH extent, and medial loss. D, Quantification of CD68+ area in medial and adventitial layers. E and F, Expression of *Tlr7* (E) and *Cxcl10* (F) in Act E+BAPN aTAADs and control aortas. Data were analyzed using two-way ANOVA. G, Aortic dilation in wild-type (WT, n=13) and *Tlr7-*deficiency (*Tlr7KO*, n=11) mice. H, Representative Movat’s staining of WT and *Tlr7KO* aTAADs at d28. I-K, Quantification of intimomedial tears (I), medial loss (J), and adventitial thickening (K) in WT and *Tlr7KO* aTAADs. Data were analyzed using two-way repeated-measures ANOVA (A, G), two-way ANOVA (E–F), and unpaired *t* tests (I–K).

Fresh IMHs occurred in 17% (2/12), 11 % (1/9), 17% (2/12) of aTAADs treated with saline, 1.0 mg/kg M5049, and 5.0 mg/kg M5049, respectively. Despite similar IMH frequences, M5049-treated aTAADs exhibited greater preservation of aortic wall structure, evidenced by fewer intimomedial tears, reduced IMH spreading, and less medial loss (Figure 3B and 3C). Additionally, M5049 treatment reduced adventitial macrophage (CD68^+^) accumulation (Figure 3D). Flow cytometry at the experimental endpoint revealed comparable relative frequencies of circulating neutrophils (Ly6G+), monocytes (Ly6C+), T-cells (CD4+ or CD8+), and B-cells (CD19+) between treatment groups (Figure S8A).

### Genetic deletion of Tlr7 attenuates medial degeneration in an independent mouse model

To genetically validate the protective effects of pharmacological TLR7 inhibition, we initially attempted to introduce *Tlr7* deficiency into the *Tgfbr1^f/f^.Myh11-CreER^+^* background. However, we accidentally found that male mice of this strain carry a functional *Tlr7* duplicate on the Y chromosome that could not be eliminated through the planned breeding strategy^21^. We therefore used an independent aTAAD model (Act E+BAPN), which similarly develops intimomedial tears, IMH, and progressive medial degeneration^11^. ATAs exposed to heat-inactivated elastase (Inact E) served as controls.

With this model, we first examined whether it recapitulates expression changes of TLR7-responsive gene observed in *Tgfbr1^iko^* aTAADs. Compared with Inact E-treated ATA, aTAADs displayed significantly higher levels of *Tlr7* (Figure 3E) and *Cxcl10* (Figure 3F) at d7, with further increases by d14. Then, we compared aTAAD development in *Tlr7^-/-^* and WT mice. Genetic deletion of *Tlr7* significantly attenuated aortic enlargement (Figure 3G). Although intimomedial tears and medial degeneration were still observed in *Tlr7^-/-^* aTAADs (Figure 3H and 3I), medial loss was significantly reduced compared to WT aTAADs (Figure 3J). Adventitial thickening was comparable between *Tlr7^-/-^* and WT aTAADs (Figure 3K). These findings provide independent genetic evidence that TLR7 contributes to aTAAD development.

### TLR7 inhibition selectively suppresses type 2 and Th17 inflammation in mouse aTAADs

To investigate the mechanisms underlying the protective effects of TLR7 inhibition, we profiled cytokines in d14 *Tgfbr1^iko^* aTAADs and blood using a 26-plex Luminex assay encompassing major mediators of distinct inflammatory responses. Rather than broadly suppressing cytokine production, M5049 exerted selective effects on the aortic inflammatory profile. Levels of Th1-associated cytokines, including IFNγ, IL1β, IL12, and TNFα, were not significantly affected (Figure 4A). In contrast, M5049 significantly reduced levels of multiple type 2-associated cytokines, including GM-CSF, IL2, IL4, IL5, IL10, and IL13 (Figure 4B). Th17-associated cytokines, including IL17, IL22, and IL23, were also significantly reduced (Figure 4C). Circulating cytokine profiles remained largely unchanged (Figure S8B to S8D).

**Figure 4.**
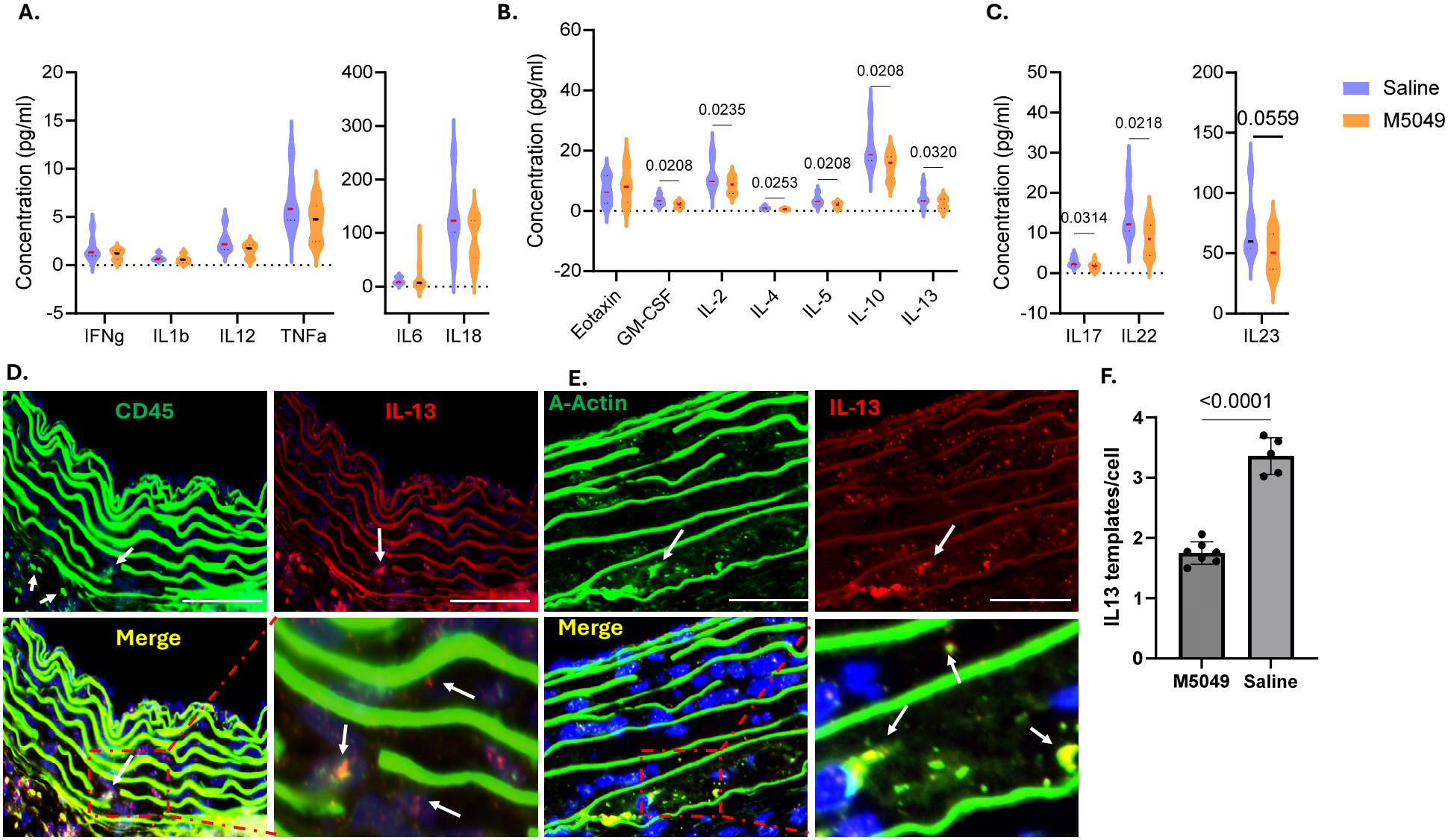
TLR-7 inhibition selectively attenuated type 2 and Th17 associated inflammatory responses in aTAADs. A-C, Levels of Th1- (A), Th2- (B), and Th17- -associated (C) cytokines measured by Luminex assays in aTAADs treated with saline (n=7) or M5049 (5.0 mg/kg, n=12) for 14 days. Data were analyzed using multiple unpaired *t* tests with Benjamini-Krieger-Yekutieli correction (FDR=0.1). D-E, Duplex fluorescent RNAscope assays using *Il13*/*Cd45* (D) and *Il13*/*Acta2* (E) probe pairs in d14 *Tgfbr1^iko^* aTAADs (n=3). Arrows indicate representative *Il13* transcripts in close proximity to *Cd45* (D) or *Acta2* (E) transcripts. F, Quantification of *ll13* transcripts within the media of d28 *Tgfbr1^iko^* aTAADs treated with M5049 (5.0 mg/kg, n=7) or saline (n=5). Transcript counts were normalized to nuclear counts and analyzed using an unpaired *t*-test. Scale bars, 50 μm.

Together, these results demonstrate that TLR7 inhibition preferentially attenuates local type 2 and Th17-associated inflammatory responses.

### TLR7 inhibition reduces medial Il13 expression in mouse aTAADs

To validate the effects of TLR7 inhibition on local cytokine expression, we examined *Il13* transcripts in *Tgfbr1^iko^* aTAADs by multiplex RNAscope. IL13 was selected because its regulation by TLR7 signaling in the aortic wall is less well characterized than that of IL17^22^. In d14 aTAADs, *Cd45* transcripts were detected primarily in the adventitia and near intimomedial tears. In contrast, *Il13* transcripts were widely distributed in the media, including regions separated from *Cd45* expressing cells by several cell diameters (Figure 4D). This distribution suggested that nonimmune cells contribute to local *Il1*3 expression. Most medial cells expressed *Acta2*, and many *Il13* transcripts were located within approximately one cell diameter of *Acta2* transcripts (Figure 4E), suggesting that medial SMCs may serve as a source of IL13. We then quantified *Il13* transcripts in the media of aTAADs treated with saline or M5049 (5.0 mg/kg) for 28 days. M5049-treated aTAADs contained significantly fewer *Il13* transcripts per cell than saline-treated controls (Figure 4F). Together with the cytokine profiling results, these findings demonstrate that TLR7 inhibition reduces local *Il13* expression at both the RNA and protein levels.

### Human aTAADs express type 2 and Th17-associated cytokines and respond to TLR7/8 stimulation

To investigate the relevance of the mouse findings to human aortic disease, we examined *IL4*, *IL13*, and *IL17* expression in human aTAADs using multiplex RNAscope. *IL4* (Figure 5A), *IL13* (Figure 5B and 5C), and *IL17* (Figure 5D) transcripts were frequently detected in the media of all examined aTAADs, although their abundance varied substantially among specimens. For all three cytokines, transcripts were frequently detected within approximately one cell diameter of *ACTA2* transcripts (Figure 5A–5C), suggesting medial SMCs as a potential source. Five of nine aTAADs exhibited close spatial proximity between *CD45* and *IL13* transcripts in the media (Figure 5C), suggesting that immune cells also contribute to local *IL13* expression. *IL17* transcripts presented a similar spatial relationship with *ACTA2* (Figure 5D), suggesting that a subset of the detected IL17 transcripts may also originate from SMCs.

**Figure 5.**
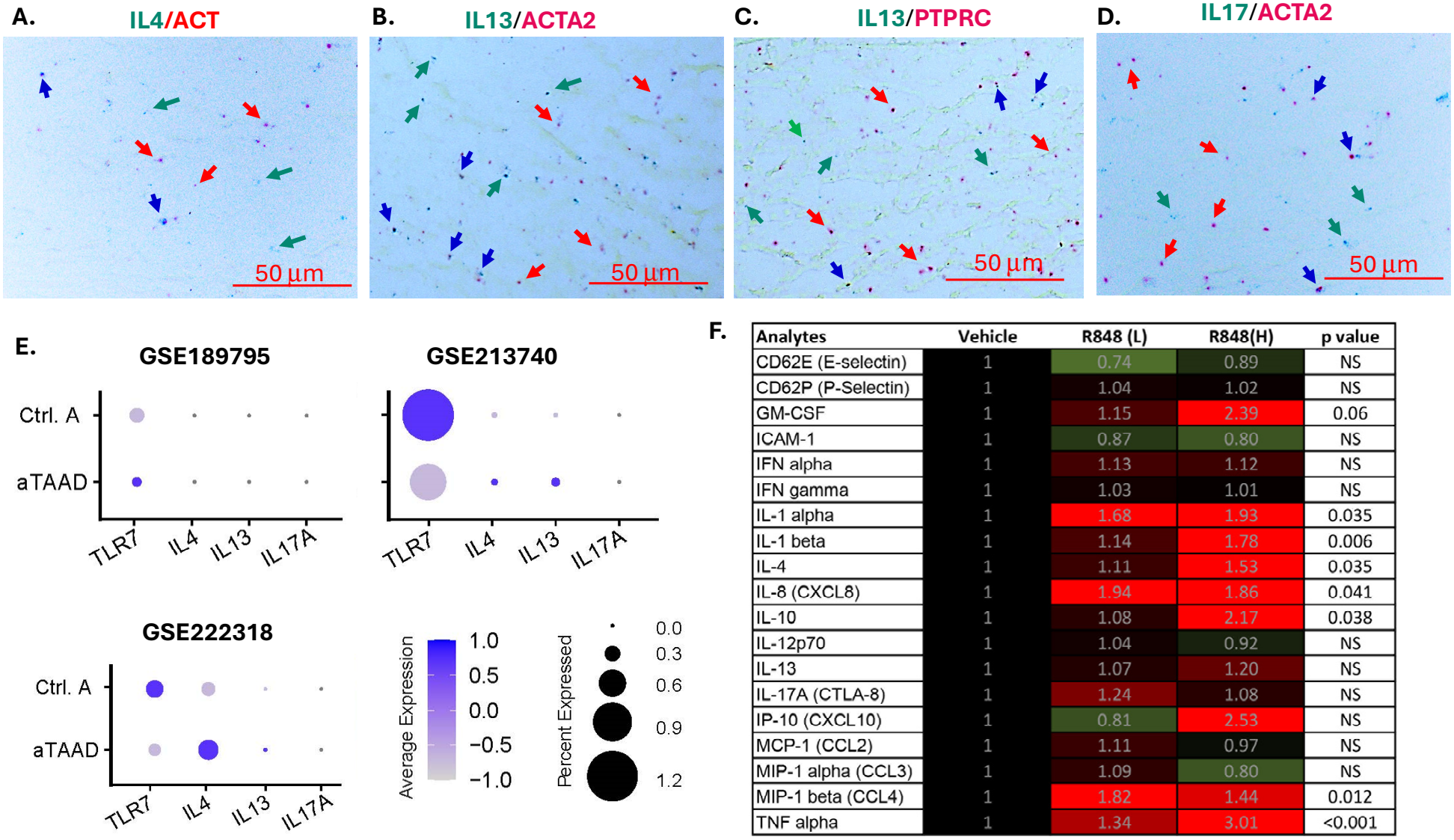
Type 2- and Th17-associated cytokines were expressed in human aTAADs, and TLR7/8 stimulation partially recapitulated the type 2 cytokine response. A-D, Duplex chromogenic RNAscope analysis of *IL4*, *IL13*, and *IL17* expression in human aTAADs (n=9). Dark blue arrows indicate cytokine transcripts in close proximity to paired target transcripts, whereas green and red arrows indicate isolated cytokine and paired target (*ACTA2* or *PTPRC*) transcripts, respectively. E, Expression of *TLR7* and the indicated cytokine genes in SMCs from three human aTAAD scRNA-seq datasets deposited in GEO. F, Cytokine production by human aTAAD cells after R848 stimulation (n=7). Data were presented as fold changes relative to vehicle treated controls and analyzed using paired *t* tests with an FDR of 0.2.

To obtain independent evidence of cytokine expression in SMCs of aTAADs, we reanalyzed SMC clusters from three published single-cell RNA-sequencing datasets (GSE189795, GSE213740, and GSE222318).

The frequency of SMCs expressing TLR7, IL4, IL13, or IL17 was generally low and varied considerably among datasets. Nevertheless, SMCs expressing these transcripts were identified across all three datasets (Figure 5E), providing independent evidence of cytokine expression in human aortic SMCs.

We next profiled cytokine production in human aTAAD-derived cell mixtures after stimulation with R848, a dual TLR7 and TLR8 agonist, because both receptors mediate ssRNA recognition in humans^23^. ow-dose R848 increased production of several mediators, including IL1α, IL8, TNFα, and MIP1β. High-dose R848 broadened the cytokine response to include IL1β, IL4, and IL10. In contrast, IFNγ was not induced at either concentration (Figure 5F). These findings demonstrate that human aTAAD cells respond to TLR7/8 stimulation by producing multiple inflammatory mediators, including cytokines associated with type 2 inflammation.

### IL13 and IL17 elicit distinct pathological responses in human aTAAD SMCs

The selective attenuation of type 2 and Th17-associated inflammation by M5049 and the detection of IL13 and IL17 transcripts in human aTAAD media prompted us to examine their direct effects on SMC survival and phenotypic remodeling, two prominent processes in aortic medial degeneration^24,25^.

Primary SMC cultures established from human aTAADs consisted of spindle-shaped cells, more than 80% of which expressed ACTA2 (Figure S9A). R837, a TLR7-selective agonist, was chosen to examine TLR7-mediated responses independently of TLR8 stimulation.

In initial experiments, p7 SMCs were treated with IL13, IL17, and/or R837 at various concentrations. Unexpectedly, IL13 at concentrations of 5.0 ng/ml or greater repeatedly caused cell loss within 24 hours, whereas comparable effects were not observed with IL17 or R837 (Figure S9B). We therefore examined cell-death-associated proteins after overnight treatment and SOX9 and RUNX2, transcription factors associated with chondrogenic and osteogenic differentiation, respectively, after two-weeks^26^. IL13 increased caspase-3 expression but had little apparent effect on SOX9 (Figure S10A and S10D), whereas IL17 increased MLKL and RUNX2 expression (Figure S10B and S10E). R837 reduced MLKL and SOX9 expression (Figure S10B and S10D), while none of the treatments consistently altered GSDMD abundance (Figure S9C).

To further characterize the effects of IL13 and IL17, we examined lower-passage (P3) SMCs from additional aTAADs, omitting R837 because its effects were predominantly inhibitory or negligible (Figure S9). IL13 significantly increased levels of full-length caspase-3, although cleaved caspase-3 was not detected (Figure 6A and 6B). This response was not observed following IL17 treatment (Figure 6A and 6C). Neither cytokine significantly altered levels of MLKL, GSDMD, or caspase-1 (Figure S11A–S11F). Flow cytometry confirmed a dose-dependent increase in cell death following IL13 treatment in SMCs from independent aTAADs (Figure 6D). Together, these results demonstrate that IL13 promotes SMC death and suggest that apoptosis may contribute to this process. Both IL13 and IL17 significantly increased SOX9 expression at concentrations below 20.0 ng/ml (Figure 6E and 6F). RUNX2 expression was not significantly affected by IL13 (Figure 6G) but increased following IL17 treatment at concentrations of 5.0 ng/ml or greater (Figure 6H).

**Figure 6.**
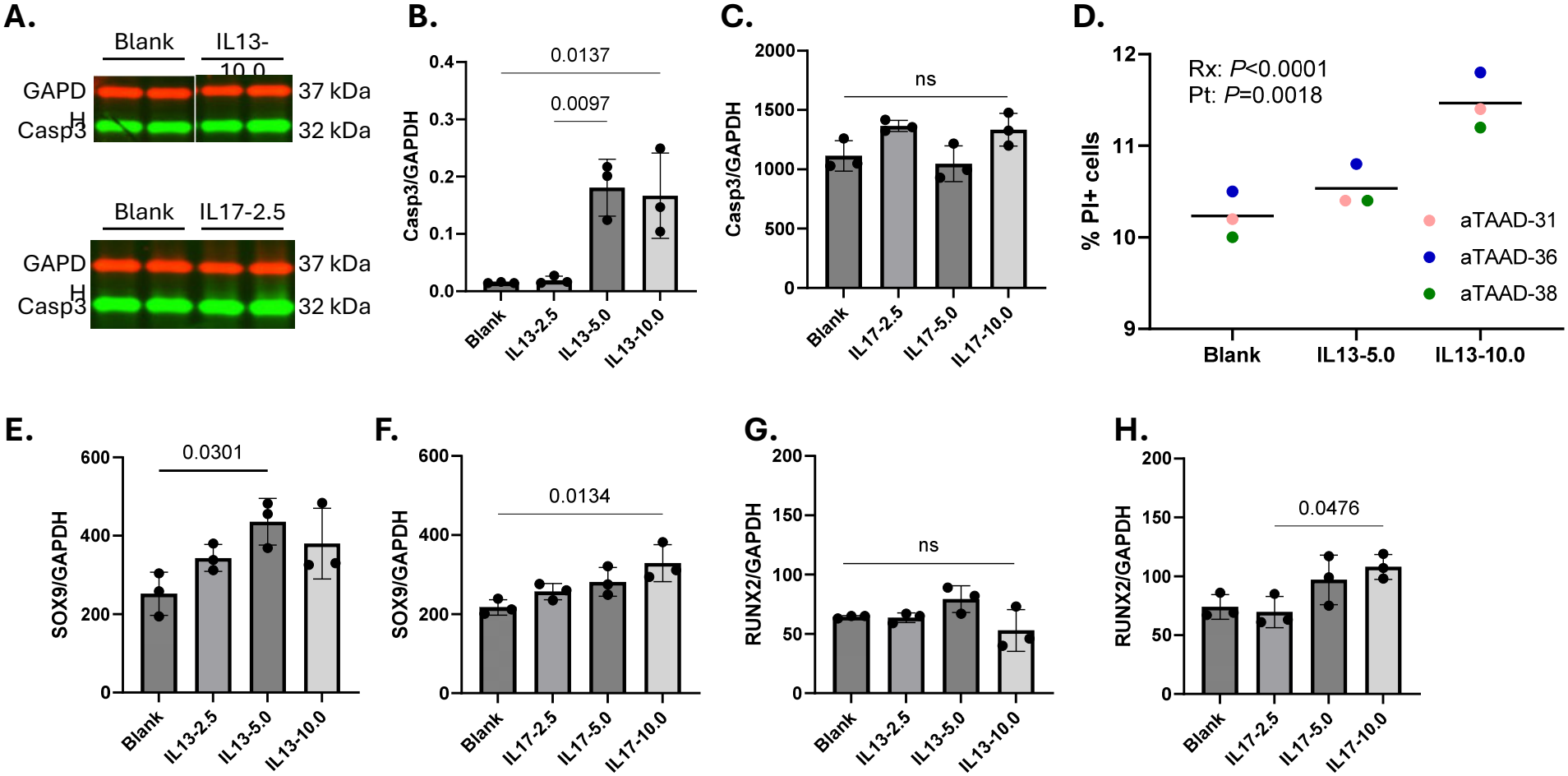
IL13 promoted SMC death, whereas IL17 induced transcriptional changes associated with SMC phenotypic reprogramming. A-C, Representative WB (A) and quantification of caspase-3 expression in primary human aTAAD SMCs treated with IL13 (B) or IL17 (C). D, Quantification of SMC death following IL13 treatment (n=3 independent aTAAD preparations). E to H, Quantification of SOX9 (E and F) and RUNX2 (G and H) in primary human aTAAD SMCs subjected to the indicated treatments. A–C and E–H were performed in triplicates using SMCs from one additional aTAAD. Data were analyzed using one-way ANOVA (B, C, E-H) or two-way RM ANOVA (D).

## Discussion

Although innate immune responses have been implicated in the pathogenesis of aTAADs^27^, the contribution of endosomal RNA-sensing pathways remains poorly understood. In this study, we identified TLR7 signaling as a driver of aortic medial degeneration. Our findings establish a role for TLR7 in shaping the local cytokine milieu, identify SMCs as potential contributors to this milieu, and link individual cytokines to distinct pathological SMC responses—SMC death and phenotypic reprogramming, two major cellular events underlying aTAAD development.

Lytic cell death can release endogenous RNAs into the extracellular space, while oxidative modification may enhance their immunostimulatory properties^28^. The coexistence of activated MLKL, oxidized RNAs, and abundant exRNAs in mouse and human aTAADs suggests that multiple pathological processes may contribute to the generation of RNA DAMPs. Moreover, RNAs isolated from advanced-stage mouse aTAADs exhibited enhanced immunostimulatory activity, suggesting that the inflammatory potential of endogenous RNAs increases as the disease progresses. Given that activation of RNA-sensing pathways can itself promote lytic cell death^7,29^, these events could form a self-amplifying cycle coupling medial injury to persistent inflammation.

Previous studies of atherosclerosis suggested that the effects of TLR7 signaling in vascular diseases may be context dependent^19, 25^. In the present study, pharmacological inhibition and genetic deletion of *Tlr7* consistently attenuated medial degeneration in two distinct mouse aTAAD models, demonstrating a pathologic contribution of TLR7 across different experimental contexts. Notably, M5049 selectively suppressed local type 2- and Th17-associated cytokines without altering local Th1-associated cytokines or systemic cytokine profiles. A similar differential cytokine response was observed in in human aTAADs, where R848 induced IL4 but not IFNγ production. These results support that TLR7 signaling in aTAADs elicits similar biological effects independent of experimental models and left species. Although TLR7 is conventionally associated with Th1 responses^30^, our findings are consistent with previous reports showing that stimulation of TLR7 enhances IL4 and IL13 production by M2 macrophages^31,32^ and NKT cells^33^. Collectively, our results establish TLR7 as a driver for aTAAD development and a pathogenic regulator that shapes the nature, rather than merely the magnitude, of local inflammation.

SMCs are recognized as sources of general inflammatory mediators, such as TNFα and IL1β, but are rarely considered sources of conventional T-cell cytokines. Although expression of IL4, IL13, and IL17 in aortic SMCs has been observed in previous studies^34,35^, evidence for their expression in situ has been limited. The present study provides the complementary spatial and single-cell transcriptomic evidence documenting *IL4*, *IL13*, and *IL17A* expression in SMCs of human aTAADs. Furthermore, medial *Il13* expression in mouse aTAADs was sensitive to TLR7 inhibition. These findings expand the conventional view of aortic SMCs from being recipients of type 2- and Th17-associated inflammatory signals to potential contributors to these inflammatory responses.

The pathological consequences of cytokine signaling appear to depend on the biological context. Notably, IL13 increased caspase-3 expression and promoted SMC death at concentrations lower than that commonly applied in previous studies^36,37^. This contrasts with a recent study showing that IL13 inhibited chemically induced apoptosis of mouse aortic SMCs^38^. Differences in the source and experimental context of SMCs may account for these divergent responses. SMCs prepared from human aTAADs may encompass distinct phenotypic states, including subpopulations particularly susceptible to IL13-induced death.

In addition to SMC depletion, osteochondrogenic remodeling has been implicated in the pathology of aged human ATAs and aTAADs. Our results demonstrate that both IL13 and IL17 increases SOX9 expression, whereas only IL17 increases RUNX2 expression, indicating distinct but overlapping effects on SMC reprogramming. Growth factors^25^ and loss of YAP/TAZ signaling^39^ have been implicated in SOX9 upregulation in aortic SMCs. The present study identifies conventional T-cell cytokines expressed locally by SMCs as additional regulators of this process. Chang et. Al. reported that combined stimulation with IL17 and IP10 induced RUNX2 expression in human coronary artery SMCs^26^, whereas IL17 alone was sufficient in our system. Human aortic SMC responses to IL17 also vary considerably among studies^40,41^.

These observations, together with the model-dependent effects of IL17 on experimental aortic dissection^42,43^, underscore the importance of cellular and tissue context in determining cytokine responsiveness.

Several important questions remain regarding the mechanisms linking TLR7 signaling to aortic medial degeneration. Although our studies using human aTAADs demonstrate the pathological relevance of IL13 and IL17 to SMC survival and phenotypic reprogramming, their contributions to TLR7-mediated medial degeneration in vivo remain to be defined. Dissecting these contributions will require consideration of the temporal dependence of cytokine actions, their individual and combined effects, and the potentially confounding effects of systemic immunomodulation. Furthermore, investigating the combined effects of these cytokines and TLR7 signaling on SMC death and reprogramming will more closely reflect the local signaling environment in aTAADs. Finally, the relative contributions of TLR7 and TLR8 to local inflammatory responses in human aTAADs warrant further investigation.

## Acknowledgments

X.Q., M.L., M.J.J., G.R.U., and Z.J. contributed to experimental design. T. L., G.S., A.G.S., E.J., and Z.J. participated in the preparation of the study’s data materials. X.Q., M.L., M.J.J., T.L., and Z.J. completed all experiments. X.Y., and G.S. performed re-analysis of human single cell RNA sequencing data. X.Q., T.L., M.J.J., and Z.J. analyzed and verified data reported in the manuscript and ensured data integrity.

## Sources of Funding

National Heart, Lung, and Blood Institute at the National Institutes of Health (grant number R01HL148019) and National Heart, Lung, and Blood Institute at the National Institutes of Health (grant number R01HL153545

## Disclosure

No disclosures

## Nonstandard abbreviations and nonstandard acronyms

aTAAD: ascending thoracic aortic aneurysm and dissection
ATA: ascending thoracic aorta
DAMP: damage-associated molecular pattern
TLR: Toll-like receptor
EEL: external elastic lamina
IEL: internal elastic lamina
BMDC: Bone marrow-derived dendritic cell
exRNA: extracellular RNAs
HCQ: hydroxychloroquine
TLR7 Signaling Shapes Local Cytokine Milieu and Drives Aortic Medial Degeneration

## Notes

### Competing Interest Statement

The authors have declared no competing interest.

